# GOLDFISH-X for multimodal and sub-kilobase genome imaging

**DOI:** 10.64898/2026.12.09.771168

**Authors:** Po-Ta Chen, Tiantian Shang, Adam Rybczynski, Bertrand J. Wong, Qianxia Zhang, Elinor DeCleene, Daniela Vega-Mendoza, Sun Hur, Jared Rowe, Jeffrey R. Moffitt, Taekjip Ha

**Author notes:** Correspondence to: Taekjip Ha.

## Abstract

DNA fluorescence *in situ* hybridization (FISH) maps genome organization in single nuclei, but detecting short targets is difficult and heat denaturation can weaken RNA and protein signals. We present exonuclease-based GOLDFISH (GOLDFISH-X), which avoids heat denaturation. Within one nonrepetitive region, estimated allele detection efficiency was 92.0% at 2.3 kb, nearly 90% at 1 kb and nearly 70% at 656 bp. We imaged genomic loci, RNA and proteins concurrently, detecting nascent RNA at 31.6% of *RIC8A* loci, compared with 16.3% in a conventional DNA FISH workflow. Two-color GOLDFISH-X measured 3D distances between the *Pdcd1* promoter and its enhancer 23.8 kb upstream, with medians differing by tens of nanometers across primary mouse T-cell populations. We mapped RAD51 relative to DNA flanking a light-induced *ACTB* break. In mouse brain sections, we quantified nascent transcription at individual *Fos* loci. GOLDFISH-X simplifies multimodal imaging for studying how genome organization relates to nuclear processes at individual loci.

## Introduction

Genome organization is linked to processes such as gene regulation^1^ and DNA repair^2,3^. In single nuclei, DNA FISH has mapped this organization from gene positions^4^ to chromatin domains and compartments^5-8^. DNA FISH combined with RNA FISH and, in some workflows, immunostaining has related chromatin folding to cell type and gene expression^9,10^ and nuclear organization to transcription^11,12^. However, conventional DNA FISH denatures genomic DNA with heat. This step can weaken earlier immunostaining and RNA FISH signals^13^ and denature some antigens^14^. Several workflows preserve RNA signals^13^ by imaging RNA, then removing the sample from the microscope to label and image DNA^9,11,12^. Aligning the RNA and DNA images adds uncertainty when locating RNA relative to its genomic locus^9,11^. Heat denaturation was also reported to disrupt chromatin structure seen by electron and super-resolution microscopy^15,16^. In addition, mapping closely spaced genes and regulatory elements requires short segments, yet DNA FISH datasets reported detection rates of about 60% at 2 kb^9^ and 50% at 5 kb^17^. Efficient detection of sub-kilobase targets remains a challenge^17^.

We therefore sought to label short, nonrepetitive DNA targets alongside RNA and proteins, without heat denaturation. CASFISH labels DNA through binding of catalytically inactive Cas9^18^ and has been combined with RNA FISH and immunostaining^19^. However, reduced detection efficiency and increased background limit its use for short, nonrepetitive targets^18,20^. RASER-FISH exposes single-stranded DNA through nucleotide analog incorporation, ultraviolet nicking and exonuclease III (Exo III) digestion^21^. It preserves chromatin features resolved by super-resolution microscopy and supports RNA FISH or protein imaging^16^, with applications to sister-chromatid cohesion and alignment^22,23^. However, sub-kilobase detection efficiency was not quantified, and analog incorporation requires DNA replication^16^, limiting direct application to non-dividing cells in primary samples and tissues. In GOLDFISH, the H840A Cas9 nickase (nCas9) nicks the non-target strand and the helicase Rep-X unwinds the DNA, exposing the target strand locally^20^. CRISPR-ExoFISH uses T7 exonuclease in place of Rep-X^24^. Both used non-crosslinking methanol-acetic acid (MAA) fixation, which may limit the fidelity of protein localization^25^. GOLDFISH also yielded no detectable signal under the tested paraformaldehyde (PFA) fixation conditions^20^.

Here we present GOLDFISH-X, which replaces Rep-X unwinding with digestion of the nicked non-target strand by Klenow fragment and Exo III (Fig. 1a). In PFA-fixed cells, GOLDFISH-X combines genomic locus imaging with RNA FISH and immunostaining in one round. It also detects DNA segments as short as 116 bp. We use it to measure promoter-enhancer distances in primary T cells, map repair proteins at an induced DNA break and quantify nascent transcription at single loci in mouse brain tissue.

**Fig. 1.**
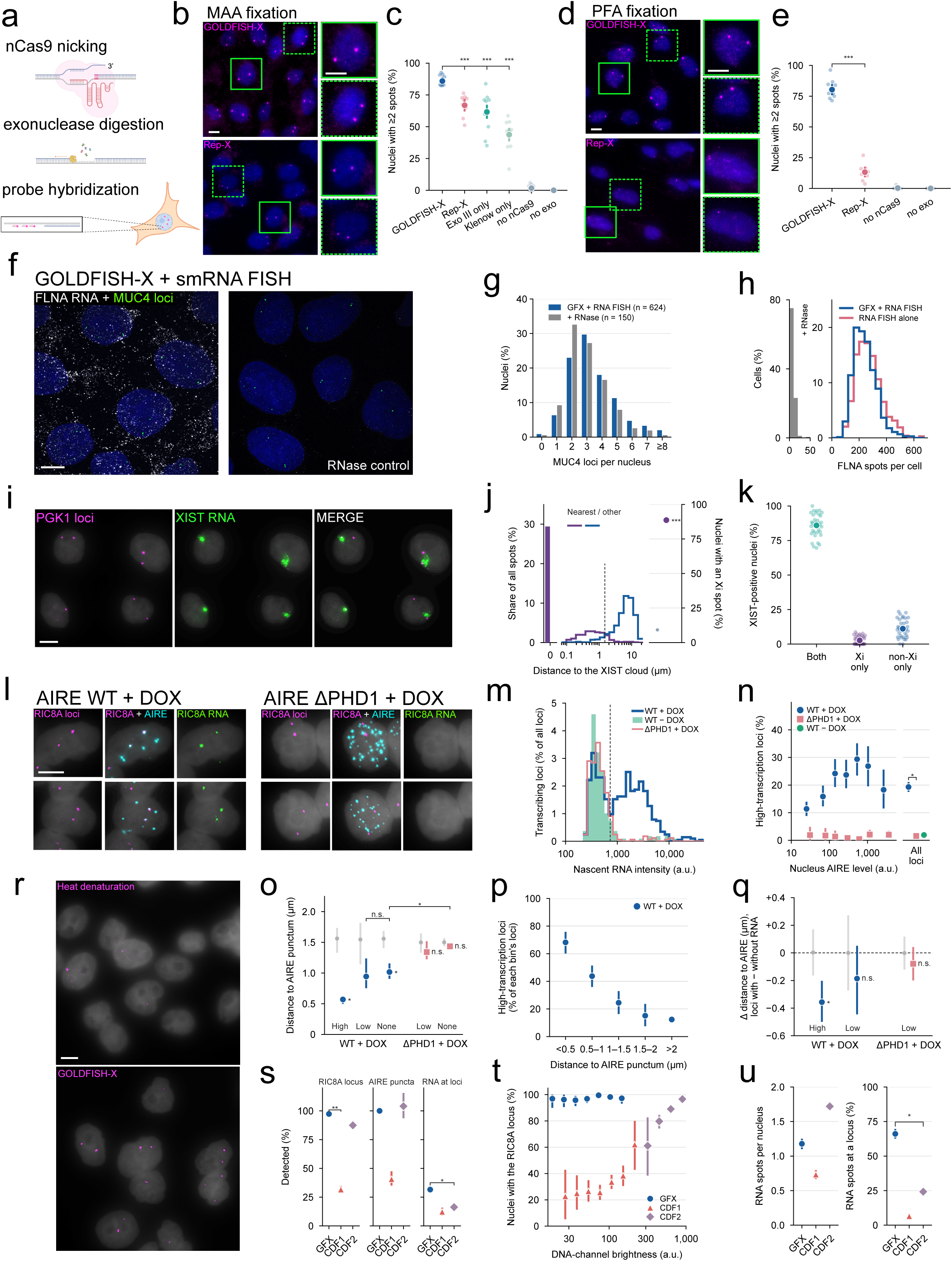
GOLDFISH-X enables multimodal DNA FISH without heat denaturation. **a**, Schematic of GOLDFISH-X. A Cas9 nickase (nCas9) nicks the non-target strand, and Klenow fragment and exonuclease III (Exo III) digest it, exposing the target strand to probes. **b**, *MUC4* DNA FISH in RPE1 cells fixed with methanol-acetic acid, by GOLDFISH-X (top) and Rep-X (bottom), *MUC4* loci in magenta and nuclei (Hoechst) in blue. Each field is 108 µm across, and its two boxed nuclei are enlarged at right. The fields show 8 of 9 and 10 of 11 whole nuclei with at least two spots, against 85.9% and 66.8% of each arm’s nuclei (c). **c**, Share of nuclei with at least two *MUC4* spots in six arms, GOLDFISH-X (nCas9, Klenow fragment and Exo III), Rep-X (nCas9 and the helicase Rep-X, as in GOLDFISH), Exo III only, Klenow only, no nCas9 and no exo (neither exonuclease), each one dish of 10 fields, with 411, 371, 336, 338, 357 and 365 nuclei, respectively. Dots with lines are each arm’s share and range, and faint dots each field’s share. **d**, As in b, in PFA-fixed RPE1 cells. The fields show 9 of 9 and 1 of 7 whole nuclei with at least two spots, against 80.4% and 13.2% of each arm’s nuclei (e). **e**, As in c, for GOLDFISH-X, Rep-X, no nCas9 and no exo, each one dish of 10 fields, with 285, 242, 326 and 245 nuclei, respectively. **f**, *MUC4* DNA by GOLDFISH-X (GFX; Cy3B, green) and *FLNA* mRNA by RNA FISH (Cy5, gray) in PFA-fixed U2OS cells, imaged in one round, with nuclei (Hoechst, blue), for GFX + RNA FISH (left) and + RNase (right). One field of each, from preparation 1, 78 µm across. **g**, Share of nuclei by *MUC4* loci per nucleus, for GFX + RNA FISH (two dishes, 624 nuclei; 348 and 276) and + RNase (one dish, 150 nuclei). U2OS carries many chromosomal gains and losses^38^, so nuclei can hold more than two loci. **h**, Share of kept cells by counted *FLNA* spots per cell, for GFX + RNA FISH (741 cells, 414 and 327 by dish) and RNA FISH alone (735; 383 and 352), two dishes pooled per outline (bins of 40 spots), and + RNase (173 cells, one dish; bins of 10). Spots count only at or above an intensity threshold that lies above most detections (Methods), so counts are lower bounds. Pooled means were 241.81 and 270.21 spots per cell, respectively. With both labels, mean counts were 85.7% and 94.0% of the RNA FISH alone counts in the two preparations. The held-out RNase check used spots per nucleus. Across 252 splits of 10 RNase fields (Methods), the held-out count was a median 3.0% (middle 95%, 2.3-4.0%) of the pooled GFX + RNA FISH count and 2.7% (2.0-3.6%) of the pooled RNA FISH alone count. **i**, One field of PFA-fixed female RPE1 cells with *PGK1* DNA by GOLDFISH-X (Cy5, magenta) and XIST RNA by RNA FISH (Cy3B, green), imaged in one round, shown as *PGK1* with nuclei (Hoechst, gray), XIST with nuclei, and the merge. The field is 76 µm across and holds four nuclei, each with one *PGK1* spot on the XIST cloud and one away from it, as in 86.0% of eligible nuclei (Both, k). **j**, *PGK1* spots within 1.5 µm of their nucleus’s XIST cloud are XIST-associated (Xi), and the rest non-associated (non-Xi). Left, each spot’s distance to the cloud, for the allele nearest the cloud in each nucleus and for the other alleles (Methods), as shares of all 1,687 spots in 782 eligible nuclei with two or more spots; distance 0 has its own axis, and the dashed line marks 1.5 µm. Right, eligible nuclei with an Xi spot, beside chance (Methods). Eligible nuclei have an XIST cloud and an unambiguous Xi call (863 of 989; 244, 309 and 310 in three dishes, pooled). **k**, Eligible nuclei by the *PGK1* spot classes they hold, Both (at least one Xi and one non-Xi spot), Xi only and non-Xi only. Dots are pooled shares, with ranges hidden behind them (83.5-88.2%, 1.6-3.8% and 9.1-13.3%), and faint dots the 36 fields’ shares. Two nuclei with no *PGK1* spot are not drawn. **l**, PFA-fixed 4D6 nuclei with doxycycline (DOX)-induced wild-type AIRE (WT + DOX, left) or induced AIRE lacking PHD1 (ΔPHD1 + DOX, right), one from each dish, imaged in one round, shown as *RIC8A* loci by GOLDFISH-X (magenta), the loci with AIRE-FLAG by immunostaining (cyan) and nascent *RIC8A* RNA by intron RNA FISH (green), each over Hoechst (gray). Both loci in each of the four nuclei are AIRE-proximal (within 2 µm of an AIRE punctum). The WT + DOX nuclei were chosen with both loci highly transcribing, and the ΔPHD1 + DOX nuclei with no nascent RNA at either locus. **m**, Nascent-RNA intensity at *RIC8A* loci, as a percentage of all the set’s loci, for WT + DOX (two dishes), WT − DOX (uninduced, one dish) and ΔPHD1 + DOX (two dishes), with 2,035, 1,088 and 1,653 loci in 826, 426 and 740 nuclei, respectively. In m-q and s-u, each mark pools a set’s dishes. The dashed line is the high-transcription threshold, 727.21 a.u. **n**, Highly transcribing loci as a percentage of each group’s loci, by nuclear AIRE level in seven groups, each drawn at the median AIRE level of its loci, for WT + DOX (circles) and ΔPHD1 + DOX (squares), with each set’s share of all loci at right (All loci). Nuclei had median AIRE levels of 122.03 a.u. (102.70-140.01) with WT + DOX and 790.25 a.u. (658.54-907.95) with ΔPHD1 + DOX. WT −DOX, a single dish, is not tested. The two WT + DOX dishes lie 16.6 and 18.3 percentage points above it, about ten times the largest difference between two dishes of one set (1.7 points). **o**, Median distance from AIRE-proximal loci to the nearest AIRE punctum, by set and by nascent RNA, High or Low (nascent RNA at or above, or below, the threshold) or None (no detectable nascent RNA), with 202, 46 and 241 WT + DOX loci and 98 and 619 ΔPHD1 + DOX loci, respectively. Pale lines and dots are chance, the middle 95% and median over random placements of each locus within its nucleus (Methods). ΔPHD1 + DOX High (9 loci) is too few to plot. Distances in o-q are for comparison only, since the channels were not aligned. **p**, Highly transcribing WT + DOX loci as a percentage of each bin’s loci, by distance to the nearest AIRE punctum, with 129, 176, 98, 86 and 1,546 loci; the >2 µm bin includes loci in nuclei with no punctum. The last bin’s range, 10.6-14.2%, is hidden by its dot. **q**, Within each nucleus, the median distance to the nearest punctum of AIRE-proximal loci with High or Low nascent RNA, minus that of loci without nascent RNA. Dots are means over nuclei holding both kinds (68, 19 and 58 nuclei, left to right), and pale lines and dots chance, with labels reassigned within each nucleus (Methods). ΔPHD1 + DOX High (5 nuclei) is too few to plot. **r**, Two fields of WT + DOX cells, one by conventional DNA FISH with heat denaturation after fixation as for GOLDFISH-X, with AIRE stained before the heat (CDF1, top), and one by GFX (bottom), showing *RIC8A* loci (magenta) over Hoechst (gray). The locus was found in 3 of the 10 whole nuclei in the CDF1 field and in 7 of the 7 in the GFX field, against 31.6% and 97.3% of each set’s nuclei, and the fields were chosen for shares close to these. All whole nuclei lie within the GFX DNA-channel brightness range. **s**, The share of nuclei with a *RIC8A* locus (826, 888 and 868 nuclei), AIRE puncta per nucleus as a percentage of GFX’s in the same preparation (GFX at 100%, without range) and the share of loci with nascent RNA (2,035, 342 and 2,210 loci; 31.6% with GFX), for GFX, CDF1 and CDF2, respectively, the CDF sets analyzed at GFX’s detection settings. CDF2 is conventional DNA FISH on cells given the initial fixation of Su et al.^11^, with AIRE stained after the heat. **t**, Share of nuclei with the *RIC8A* locus found, by DNA-channel brightness (Methods), in half-octave bins of 15 or more nuclei. **u**, RNA spots per nucleus, and the share of them at a *RIC8A* locus (Methods). Scale bars, 10 µm. Display ranges were set separately for each image in **b**, **d**, **f**, **i**, **l** and **r**. See [Supplementary Table X] for acquisition and projection settings. **Statistics.** Each dish is a separate preparation. In c and e, each arm is one dish and tests run across its 10 fields, so they ask whether arms differ by more than fields vary within one dish, not whether the difference reproduces in another dish. The other tests use dishes as units. Tests are two-sided, except those comparing WT + DOX with ΔPHD1 + DOX in n and o, which are one-sided because ΔPHD1 was known to lack AIRE’s transcriptional activity^29^; these report a one-sided 95% bound in place of the interval. Tests behind one sentence of the text are Holm-adjusted together (adj. *p*). Stars give the adjusted *p*, below 0.05 (*), 0.01 (**) or 0.001 (***), with n.s. otherwise. Ranges are the middle 95% of 2,000 redraws of each dish’s nuclei. Readouts leave out nuclei touching the image border, except the kept cells in h (Methods). Estimates carry 95% confidence intervals (CI), and the text quotes pooled values. **c**, Welch’s *t*-tests over field shares, GOLDFISH-X minus Rep-X +19.1 percentage points (95% CI 13.0-25.2; *t* = 6.77, df = 13.40; adj. *p* = 2.3 × 10⁻⁵), minus Klenow only +42.6 (33.5-51.6; *t* = 10.40, df = 10.94; adj. *p* = 1.6 × 10⁻⁶) and minus Exo III only +24.9 (13.5-36.4; *t* = 4.84, df = 10.18; adj. *p* = 6.5 × 10⁻⁴). **e**, GOLDFISH-X minus Rep-X, Welch’s *t*-test over field shares, +67.6 points (95% CI 61.1-74.1; *t* = 21.85, df = 17.51; *p* = 3.8 × 10⁻¹⁴). **h**, GFX + RNA FISH over RNA FISH alone, mean spots per cell, one-sample *t*-test over the two preparations’ log ratios, 0.90 times (95% CI 0.50-1.62; *t* = −2.33, df = 1; *p* = 0.26). **j**, Each dish’s Xi share over its chance, one-sample *t*-test on the log over the three dishes, 9.65 times (95% CI 9.29-10.02; *t* = 259.36, df = 2; *p* = 1.5 × 10⁻⁵). **n-u**, One-sample *t*-tests over two dishes, df = 1, paired by preparation where two sets are compared. **n**, WT + DOX minus ΔPHD1 + DOX, highly transcribing share of all loci, +17.8 points (one-sided 95% bound +9.1; *t* = 12.87; *p* = 0.025; the bracket), and at matched AIRE level by Mantel-Haenszel weights, +20.2 points (bound +8.8; *t* = 11.16; *p* = 0.028; not drawn). **o**, Each dish’s median less its chance median, marked beside each column. WT + DOX High −1.01 µm (95% CI −1.41 to −0.61; *t* = −31.79; adj. *p* = 0.020) and None −0.54 µm (−0.64 to −0.45; *t* = −72.01; adj. *p* = 0.018) form one family, and ΔPHD1 + DOX Low −0.15 µm (−0.25 to −0.05; *t* = −19.42; adj. *p* = 0.066) and None −0.08 µm (−0.43 to +0.28; *t* = −2.74; adj. *p* = 0.22) another. The brackets compare columns less their chance, WT + DOX Low against None, +0.03 µm (−2.21 to +2.26; *t* = 0.16; *p* = 0.90), and WT + DOX None against ΔPHD1 + DOX None, −0.47 µm (one-sided 95% bound −0.24; *t* = −13.20; *p* = 0.024). **p**, Within each WT + DOX dish, the highly transcribing share under 0.5 µm from a punctum minus that with none within 2 µm, +55.9 points (95% CI 27.4-84.4; *t* = 24.88; *p* = 0.026; not drawn). **q**, Each dish’s mean less its exact chance center, Holm within each set, marked beside each column. WT + DOX High −0.36 µm (95% CI −0.42 to −0.30; *t* = −74.28; adj. *p* = 0.017) and Low −0.18 µm (−0.42 to +0.05; *t* = −9.90; adj. *p* = 0.064); ΔPHD1 + DOX Low −0.08 µm (−0.79 to +0.63; *t* = −1.43; *p* = 0.39). **s**,**u**, The fraction of nuclei with a detected locus was 65.7 percentage points higher with GFX than with CDF1 (95% CI 58.3-73.1; *t* = 112.65; adj. *p* = 0.0057, adjusted with the brightness-restricted comparison). GFX minus CDF2 was +42.3 points for the fraction of RNA spots at a locus (32.1-52.5; *t* = 52.64; adj. *p* = 0.024) and +15.2 points for the fraction of loci with nascent RNA (6.8-23.6; *t* = 22.89; adj. *p* = 0.028), adjusted together.

## Results

### GOLDFISH-X enables multimodal DNA FISH without heat denaturation

#### Digesting the non-target strand by exonuclease improves DNA FISH detection over Rep-X unwinding

We first asked whether GOLDFISH-X would improve detection and yield brighter spots compared with Rep-X unwinding. We targeted a nonrepetitive 2.3-kb region of *MUC4* in human RPE1 cells fixed with MAA, the fixative used in the original protocol (Fig. 1b). With matched probes and imaging, GOLDFISH-X detected at least two *MUC4* spots in 85.9% of nuclei, compared with 66.8% for Rep-X, 43.8% for Klenow alone and 61.6% for Exo III alone (Fig. 1c). The controls without nCas9 or without exonucleases yielded means of 0.16 and 0 spots per nucleus, respectively (Fig. S1A). Median spot intensity with GOLDFISH-X was 1.89 times that with Rep-X (Fig. S1B; see Discussion).

#### GOLDFISH-X enables non-denaturing DNA FISH in PFA-fixed cells

We then compared GOLDFISH-X with Rep-X unwinding at the same *MUC4* region in RPE1 cells fixed with an optimized PFA protocol (Fig. 1d; see Methods). GOLDFISH-X detected at least two *MUC4* spots in 80.4% of nuclei, compared with 13.2% for Rep-X (Fig. 1e). The controls without nCas9 or without exonucleases yielded means of 0.06 and 0.01 spots per nucleus, respectively (Fig. S1A). Median spot intensity and median signal-to-background ratio (SBR) with GOLDFISH-X were 2.20 and 1.94 times those with Rep-X, respectively (Fig. S1D). Dim Rep-X spots may have fallen below the detection threshold, which could make both ratios conservative.

#### GOLDFISH-X enables one-round imaging of a DNA locus and single mRNA molecules in the same cells

In PFA-fixed U2OS cells, we combined GOLDFISH-X labeling of the silent *MUC4* locus^26^ with single-molecule RNA FISH^27^ for *FLNA* mRNA and imaged both targets in the same round. We used RNA FISH alone as a reference for *FLNA* spot counts. To check how RNA removal affected the two signals, we treated a separate dish with RNase before hybridization.

We detected *MUC4* loci and individual *FLNA* mRNA molecules in the same cells (Fig. 1f). Of the analyzed nuclei, 92.6% had at least two detected *MUC4* loci and 1.0% had none (Fig. 1g). With the same intensity threshold in both conditions, the mean *FLNA* spot count per cell with both labels was 89.5% of the mean with RNA FISH alone (Fig. 1h). After RNase treatment, *MUC4* loci remained detectable (Fig. 1f,g). In a separate per-nucleus analysis of RNase-treated fields held out from threshold setting, the *FLNA* spot count was 2.7% of that with RNA FISH alone (Fig. 1h). The selective response to RNase supported distinct DNA and RNA readouts.

#### GOLDFISH-X detects *PGK1* in XIST-marked heterochromatin

We next asked whether GOLDFISH-X could label a DNA locus in heterochromatin. In female-derived RPE1 cells, one *PGK1* allele lies on the XIST-coated inactive X (Xi)^28^. We targeted a 2.3-kb region at *PGK1* and used XIST RNA FISH to identify Xi.

We applied the same DNA and RNA imaging workflow to detect *PGK1* spots alongside XIST clouds (Fig. 1i). The mean *PGK1* count was 2.04 spots per nucleus. Of the analyzed nuclei, 90.0% had at least two *PGK1* spots and 88.9% had a detectable XIST cloud (Fig. S1H). In XIST-positive nuclei, we classified *PGK1* spots within a set distance of the cloud as XIST-associated (Xi) and those farther away as non-associated (non-Xi).

We detected at least one XIST-associated *PGK1* spot in 88.6% of XIST-positive nuclei eligible for allele assignment, compared with 9.2% expected from random spot positions within the same nuclei (Fig. 1j). Both spot classes were detected in 86.0% of these nuclei, with only non-Xi spots in 11.1% and only Xi spots in 2.7% (Fig. 1k). Among nuclei with both classes, Xi spots were dimmer than the same nucleus’s non-Xi spots in 74.4%, and their intensity was a median of 34.1% lower (Fig. S1J).

#### GOLDFISH-X relates the proximity of AIRE puncta to nascent transcription at individual *RIC8A* loci

Inducing AIRE expression in the 4D6 human thymic epithelial cell line increased nascent transcription across AIRE-bound regions, including *RIC8A*^29^. At this locus, ChIP-seq showed AIRE enrichment, and RNA FISH combined with immunostaining showed nascent RNA foci near AIRE puncta. ChIP-seq averaged over many cells, and the RNA FISH identified loci with detectable nascent RNA. We therefore asked how proximity to AIRE puncta relates to transcription at individual *RIC8A* loci, including those without detectable nascent RNA. Using the same doxycycline (DOX)-inducible system, we imaged a 2.5-kb region at the *RIC8A* locus by GOLDFISH-X, nascent *RIC8A* RNA by intron RNA FISH, and FLAG-tagged AIRE protein by immunostaining in one round. We compared induced wild-type (WT) AIRE, uninduced WT AIRE, and induced AIRE lacking its histone-binding PHD1 domain (ΔPHD1). ΔPHD1 is a loss-of-function variant despite forming nuclear puncta^29^.

We detected *RIC8A* loci, nascent *RIC8A* RNA, and AIRE puncta in the same nuclei (Fig. 1l). With induced WT AIRE, 84.9% of analyzed nuclei had at least two detected *RIC8A* loci and 2.7% had none. We classified loci as highly transcribing if their nascent RNA intensity reached a threshold set to include at most 2% of loci in the WT AIRE control without DOX (WT − DOX, Fig. 1m). At this threshold, 19.3% of *RIC8A* loci were highly transcribing with induced WT AIRE, compared with 1.6% with induced ΔPHD1. This difference persisted at each matched nuclear AIRE level (see Methods), with observed highly transcribing fractions of 11.4-29.4% for WT AIRE and 0.5-2.1% for ΔPHD1 (Fig. 1n).

Marking *RIC8A* loci let us localize AIRE puncta relative to loci without detectable nascent RNA. Among loci within 2 µm of an AIRE punctum (AIRE-proximal loci), the median distance from highly transcribing loci to the nearest WT AIRE punctum was 0.99 µm shorter than chance. Notably, at loci without detectable nascent RNA, the median distance was still 0.54 µm shorter than chance with WT AIRE, against 0.07 µm with ΔPHD1 (Fig. 1o, see Discussion).

High transcription was more frequent at *RIC8A* loci near WT AIRE puncta. With WT AIRE, 68.2% of loci within 0.5 µm of a punctum were highly transcribing, compared with 12.4% of loci with no punctum within 2 µm (Fig. 1p). Among AIRE-proximal loci in the same nucleus, highly transcribing loci lay on average 0.36 µm closer to their nearest WT AIRE punctum than loci without detectable nascent RNA (Fig. 1q).

#### GOLDFISH-X improves joint detection of *RIC8A* loci and nascent RNA in one imaging round

We compared GOLDFISH-X and conventional DNA FISH (CDF) in one imaging round, using the same RNA and protein labels in matched preparations of cells expressing induced WT AIRE. In CDF1, we fixed cells as for GOLDFISH-X and stained AIRE before heat denaturation. In CDF2, we used the initial fixation described by Su et al.^11^ and stained AIRE after DNA FISH. CDF1 detected a *RIC8A* locus in 31.6% of nuclei, compared with 97.3% for GOLDFISH-X, a gap that held among nuclei within the GOLDFISH-X DNA-channel brightness range (Fig. 1r-t). CDF2 detected a *RIC8A* locus in 87.4% of nuclei and yielded 104.1% as many AIRE puncta per nucleus as GOLDFISH-X (Fig. 1s). Although CDF2 detected 1.72 RNA spots per nucleus, against 1.18 with GOLDFISH-X, a smaller fraction could be assigned to a detected *RIC8A* locus (24.2% vs 66.1%, Fig. 1u, see Discussion). Nascent *RIC8A* RNA was detected at 16.3% of loci with CDF2, about half the share with GOLDFISH-X (Fig. 1s).

Together, GOLDFISH-X let us image genomic loci in PFA-fixed cells without heat denaturation, including a locus in XIST-marked heterochromatin. In the same round as DNA, we imaged single mRNA molecules in one experiment and both nascent RNA and a transcription factor in another.

### GOLDFISH-X detects 116-bp DNA targets and resolves regulatory elements 23.8 kb apart along the genome

#### GOLDFISH-X detects nearly 70% of MUC4 alleles at 656 bp and nearly 30% at 116 bp

GOLDFISH-X exposes single-stranded DNA locally at its target and yields high SBR (Fig. 1). We asked how short a DNA segment it could detect. In PFA-fixed RPE1 cells, we used Cy5-conjugated oligonucleotides (1-layer probes) to label the same 2,335-bp *MUC4* region as in Fig. 1. We used subsets of the same probe sequences to label shorter segments (1,043, 656 and 327 bp). The 1,043-bp segment was labeled with Cy3B and served as the anchor for the two shorter Cy5-labeled segments. A two-color latent-class (capture-recapture) model used spot counts per nucleus and, where available, matches between the two colors to estimate each probe set’s detection efficiency and the number of non-specific spots per nucleus (Methods). At 2,335 bp, GOLDFISH-X detected an estimated 92.0% of *MUC4* alleles (Fig. 2a,b), compared with a median per-segment detection rate of about 60% at 2 kb in one published DNA FISH dataset (ref. 9, Extended Data Fig. 2b,d). The estimated non-specific count at 2,335 bp was 0.03 spots per nucleus (Fig. S2A). Estimated allele detection was 89.5% at 1,043 bp, 68.8% at 656 bp and 48.6% at 327 bp (Fig. 2b).

**Fig. 2.**
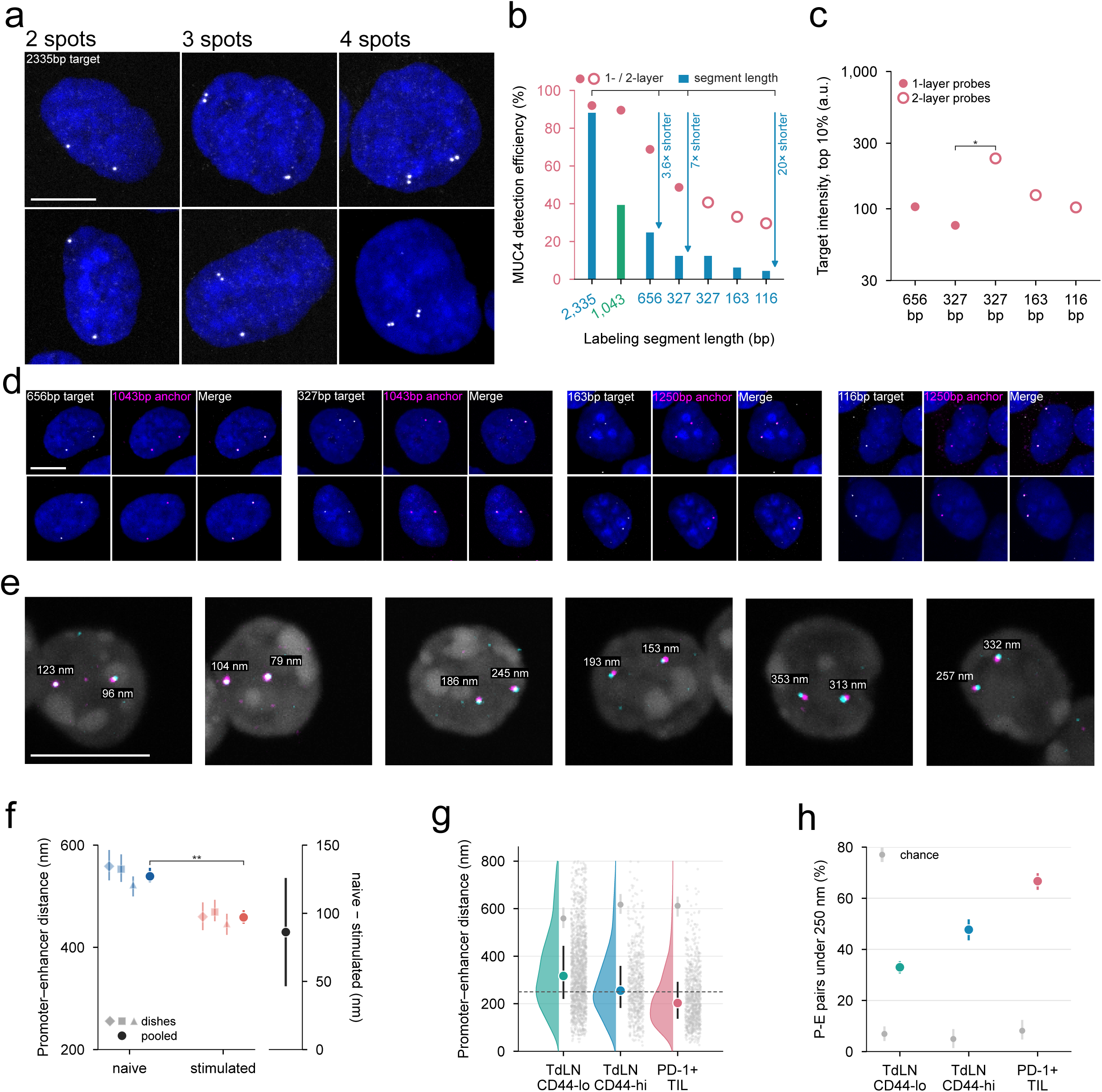
GOLDFISH-X detects 116-bp DNA targets and resolves regulatory elements 23.8 kb apart along the genome. **a**, *MUC4* at 2,335 bp (1-layer probes, white) in PFA-fixed RPE1 nuclei (Hoechst, blue) whose two alleles show as two, three and four spots (left to right), since two spots of one color within 1 µm in 3D count as one allele (Methods). One nucleus from each dish per column. **b**, Estimated detection efficiency of *MUC4* probe sets in PFA-fixed RPE1 cells (Methods). Filled dots, 1-layer probes; open dots, 2-layer probes; each pools both dishes, with its range. Bars give segment lengths to scale, and arrows the fold reduction from 2,335 bp. Green bar, the 1,043-bp anchor (Cy3B). Its dot shows the mean of the anchor’s detection estimates in the 656- and 327-bp datasets. Spots were counted at or above 40, 50, 20, 20, 75, 68 and 68 a.u., left to right. **c**, 90th-percentile target intensity among anchor-marked alleles (Methods); each dot pools both dishes, with its range. The non-specific signal level (Methods) was also about four times as high with the 2-layer probes at 327 bp, so brighter target spots did not mean more alleles detected (**b**). **d**, Nuclei with both alleles detected at 656 and 327 bp (1-layer probes) and at 163 and 116 bp (2-layer probes), each shown as the target (white), its anchor (magenta; 1,043 bp at 656 and 327 bp, 1,250 bp at 163 and 116 bp) and the merge, with Hoechst (blue). Two nuclei per length, one from each dish except at 656 bp, where both come from one dish. They were chosen with exactly two target and two anchor spots. **e-h**, *Pdcd1* promoter (Cy5) and enhancer (Cy3B) labeled in PFA-fixed mouse CD8+ T cells. **e**, Six nuclei of PD-1+ tumor-infiltrating lymphocytes (TILs), each with exactly two promoter spots (magenta) and two enhancer spots (cyan) forming two promoter-enhancer (P-E) pairs over Hoechst (gray), with overlap in white. Two nuclei were selected per distance range, each with at least one pair in that range (under 115 nm, 160-203 nm or 250-334 nm). The two pairs in each nucleus were at least 2 µm apart in projection. Labels give each pair’s 3D distance. **f**, Median distance over P-E pairs within 1.5 µm (Methods) in CD8+ T cells isolated from mouse spleen, naive or stimulated *in vitro*. Left, dish medians and pooled medians, with ranges; right, the difference between the means of the dish medians, with its 95% confidence interval (CI). The pooled naive median exceeded the pooled stimulated median by 80.33 nm. Distances leave out 432 of 3,332 naive and 401 of 3,453 stimulated P-E pairs with a spot that moved during imaging (Methods). **g**, Distances of P-E pairs within 800 nm in OT-I CD8+ T cells from mice bearing ovalbumin-expressing B16 melanoma tumors, in CD44-low and CD44-high PD-1− cells of the tumor-draining lymph node (TdLN) and in PD-1+ TILs. Shapes, density; small gray dots, P-E pairs; black bars, interquartile range; colored dots, medians with ranges; large gray dots, chance’s medians with ranges (559.07, 617.14 and 611.97 nm); dashed line, 250 nm. Chance places each promoter at random positions in its nucleus and pairs it by the same rule (Methods). **h**, Share of P-E pairs under 250 nm, and chance’s share, each with its range. Scale bars, 10 µm. Display ranges were set separately for each image in **a**, **d** and **e**. See [Supplementary Table X] for acquisition and projection settings. **Statistics.** Each dish is one preparation and the unit of every test. **b**,**c**, Two dishes per probe set, with 1,287-2,014 nuclei (**b**) and 2,956-5,053 alleles (**c**) per probe set. **f**, Three dishes per state, with 792, 1,062 and 1,046 (naive) and 883, 1,079 and 1,090 (stimulated) P-E pairs. **g**,**h**, One dish per population, with 1,491, 612 and 817 P-E pairs. Ranges are the middle 95% of 2,000 bootstrap resamples of nuclei within each dish. **c**, At 327 bp, the 2-layer probes’ value was 2.95 times the 1-layer probes’ (95% CI 1.70-5.14; Welch’s *t*-test on log dish values, two dishes against two, *t* = 11.21, df = 1.55, *p* = 0.018). **f**, Mean dish medians, naive minus stimulated, 86.20 nm (95% CI 46.49-125.92 nm; Welch’s *t*-test on dish medians, three dishes against three, *t* = 6.60, df = 3.26, *p* = 0.0054). All tests are two-sided. Stars give *p*, below 0.05 (*) or 0.01 (**).

To detect segments shorter than 327 bp, we used a 2-layer design with separate genomic primary probes and dye-labeled readout probes to boost spot brightness. At the 327-bp target, the 90th percentile of target intensity across anchor-marked alleles was about three times as high with 2-layer probes as with 1-layer probes under the same imaging settings (232.70 vs 75.69 a.u., *p* = 0.018, Fig. 2c). With 2-layer probes, GOLDFISH-X detected an estimated 40.7% of alleles at 327 bp, 33.1% at 163 bp and 29.6% at 116 bp, about one-twentieth the length of the 2,335-bp region (Fig. 2b,d).

#### Two-color GOLDFISH-X measures 3D *Pdcd1* promoter-enhancer distances across primary CD8+ T-cell populations

We next asked whether two-color GOLDFISH-X could resolve closely spaced regulatory elements and measure their 3D separation in primary mouse T cells. We chose the *Pdcd1* promoter and its exhaustion-specific enhancer 23.8 kb upstream^30,31^. Two-color DNA FISH typically uses probe sets spanning about 10-200 kb^32^. Chromatin tracing has reached finer steps through tens of sequential hybridization rounds after heat denaturation^9^. In primary T cells, Jay et al. traced the *Ets1-Fli1* locus in 30-kb steps, larger than the genomic spacing of the *Pdcd1* pair^33^.

GOLDFISH-X labeled the promoter and the enhancer in two colors in one round. We imaged them on a spinning-disk confocal microscope and located each spot in its own channel (Fig. 2e). We defined a promoter-enhancer (P-E) pair as two spots of different colors in the same nucleus that were each other’s nearest neighbors in 3D, within a set pairing distance (Fig. S2E; Methods). Among CD8+ T cells isolated from mouse spleen, the pooled median P-E distance was about 80 nm shorter in cells stimulated *in vitro* than in non-stimulated naive cells (458.72 vs 539.05 nm, *p* = 0.0054 for the comparison of dish medians, Fig. 2f).

We observed a similar pattern in OT-I CD8+ T cells from mice bearing ovalbumin-expressing B16 melanoma tumors *in vivo*. In the tumor-draining lymph node (TdLN), where both populations were PD-1 negative, the median P-E distance was longer in naive-like CD44-low cells than in antigen-experienced CD44-high cells (316.93 vs 255.22 nm) and shortest in PD-1+ tumor-infiltrating lymphocytes (TILs) at 203.11 nm (Fig. 2g). The fractions of P-E pairs separated by less than 250 nm were 33.0%, 47.7% and 66.7%, respectively, compared with 6.9%, 4.9% and 8.2% expected by chance (Fig. 2h, see Methods).

Together, GOLDFISH-X enables us to detect DNA segments down to 116 bp and measure differences of tens of nanometers in the median 3D distance between the *Pdcd1* promoter and its enhancer (23.8 kb upstream) across primary CD8+ T-cell populations.

### GOLDFISH-X maps repair proteins at an induced DNA break

#### GOLDFISH-X detects RAD51 association at a light-induced DNA break

GOLDFISH labeling of a single 7.2-kb DNA segment upstream of a light-induced *ACTB* break has been combined with repair protein immunostaining^25^. We asked how the association of RAD51 with the cut locus changed over time and where RAD51 localized relative to DNA on both sides of the break. We used light-activated Cas9 ribonucleoprotein (vfCRISPR^34^) to induce synchronized DNA double-strand breaks (DSBs) at *ACTB* exon 2 in RPE1 cells. We fixed cells 15 min to 3 h after photoactivation, alongside uncut controls without Cas9 or without light. GOLDFISH-X labeled about 3 kb of DNA starting about 1.5 kb from the cut on each side. In Datasets 1 and 2, we labeled the upstream side of the cut and imaged RAD51 with γH2AX or BRCA1, respectively (Fig. 3a,b). In Dataset 3, we labeled both sides of the cut and imaged RAD51. Across the three datasets, 42.1-62.6% of upstream labels in cut dishes were within 700 nm of a RAD51 focus, compared with 1.1-11.4% in uncut dishes (adj. *p* = 0.0014, 0.0014 and 0.0032 for Datasets 1, 2 and 3, respectively). The three datasets’ association rates agreed within 10.0 percentage points at shared time points (Fig. S3A).

**Fig. 3.**
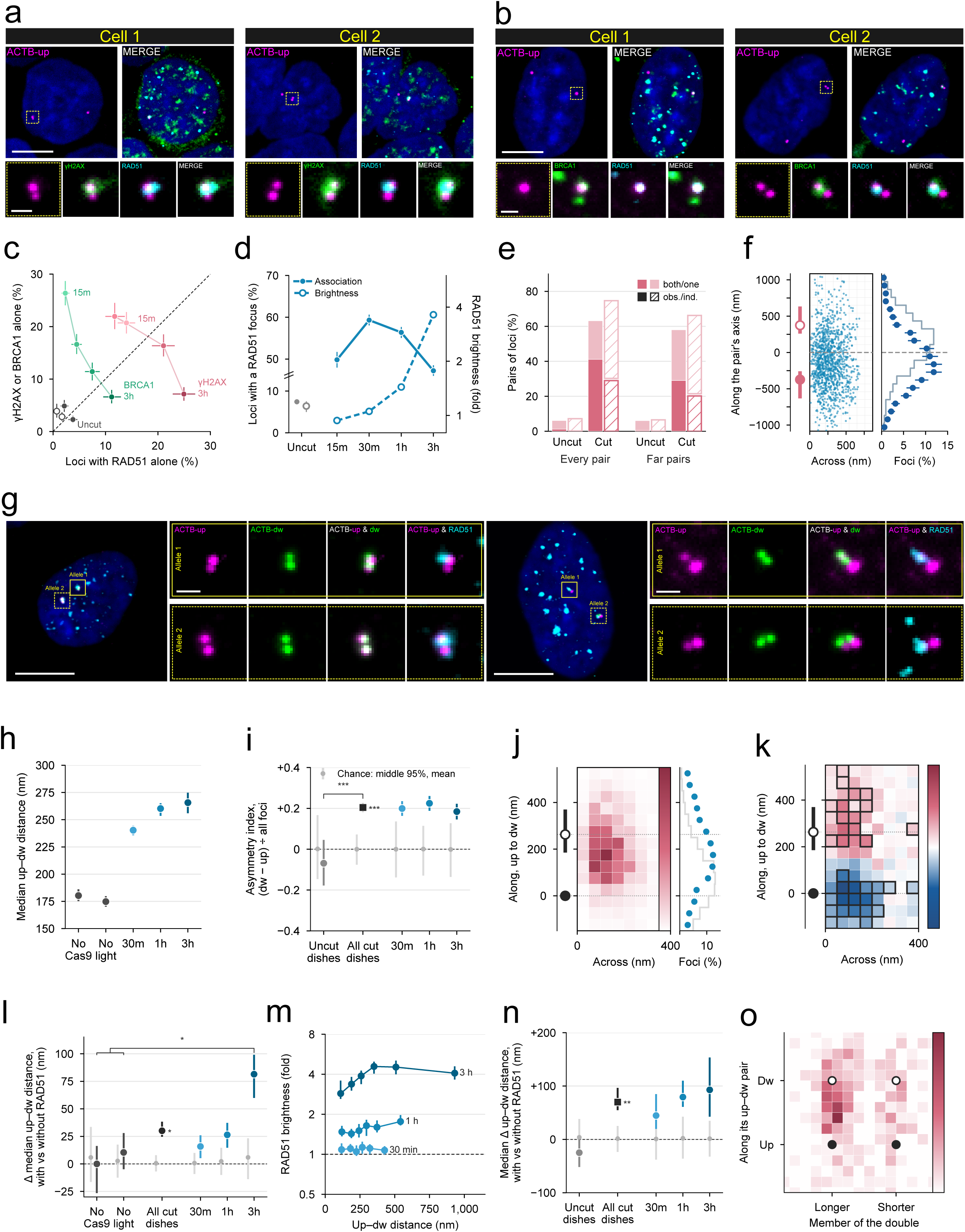
GOLDFISH-X maps repair proteins at an induced DNA break. Light-activated Cas9 (vfCRISPR) cut *ACTB* exon 2 in RPE1 cells, which were PFA-fixed 15 min to 3 h after photoactivation. Uncut controls were not electroporated (No Cas9) or were electroporated with Cas9 but not photoactivated (No light). Datasets 1 and 2 image RAD51 with γH2AX or BRCA1, respectively, at DNA labeled upstream of the cut (up), one dish per condition. Dataset 3 images RAD51 at DNA labeled upstream and downstream (dw), with one dish per time point in each of two batches and its uncut dishes in the first, and its panels pool each time point’s two dishes. **a**, Two nuclei from Dataset 1’s 1 h dish, each with one locus pair whose loci are both γH2AX-positive, with RAD51 foci within 700 nm only on the side of the locus with the higher γH2AX score, and one other locus without a partner, γH2AX or RAD51. A locus pair is two labeled loci of one nucleus that are each other’s only partner within 2 µm in 3D. Above, *ACTB*-up (magenta) with Hoechst (blue), and the merge with γH2AX (green) and RAD51 (cyan). Below, the dashed box enlarged, as *ACTB*-up alone, γH2AX with *ACTB*-up, RAD51 with *ACTB*-up, and the merge of the three. **b**, Two nuclei from Dataset 2’s 1 h dish, laid out as in **a** with BRCA1 (green) in place of γH2AX. Cell 1 has only two loci, neither with a partner, the enlarged one with BRCA1 and RAD51 foci within 700 nm and the other with neither. Cell 2 has a locus pair, enlarged, with BRCA1 and RAD51 foci within 700 nm of one locus, and its other loci have no partner or focus. **c**, Labeled loci with γH2AX or BRCA1 alone plotted against loci with RAD51 alone (%), per dish of Dataset 1 (γH2AX) or 2 (BRCA1), with ranges in both directions (851-2,337 loci per dish). A locus carries RAD51 or BRCA1 when a focus lies within 700 nm in 3D, and γH2AX when a call on the signal around it is positive (Methods); alone means without the other protein. Paths join each dataset’s cut dishes from 15 min to 3 h, uncut dishes are gray with No Cas9 hollow, and the dashed diagonal marks equal shares. Each dataset is compared only with itself, because the alone shares depend on how readily each protein is called. **d**, Association (filled marks, solid line, left axis broken between 10% and 45%), the percentage of labeled loci with a RAD51 focus, and brightness (hollow marks, dashed line, log right axis), the median fold of those foci over each nucleus’s reference, the median brightness of its RAD51 spots more than 700 nm from every labeled locus. Marks show pooled estimates with ranges. Uncut pools six No Cas9 and No light dishes from Datasets 1-3. Values at 15 min pool Datasets 1 and 2 (two dishes). Values at 30 min, 1 h and 3 h pool Datasets 1-3 (four dishes per time point). Columns hold 10,615, 4,301, 8,135, 8,165 and 7,709 loci (Uncut to 3 h) and 875, 2,140, 5,278, 5,104 and 4,342 RAD51 foci. **e**, Dataset 1’s locus pairs with both or one locus γH2AX-positive, observed (obs.) beside the shares predicted by independent marking from each dish’s own marking rate, summed over dishes (ind.). Far pairs lie 880 nm or more apart. Uncut pools No Cas9 and No light (828 pairs, 376 far), and Cut the four cut dishes (1,567 pairs, 596 far). No range is drawn. **f**, RAD51 foci around Dataset 1’s locus pairs in the four cut dishes combined, each pair turned so its loci lie on a vertical line through the center, the locus with the higher γH2AX score (Methods) at the bottom (filled pink) and the other open. Each dot is one focus within 700 nm of either locus, drawn once. Left, each locus’s position (median, 10th-90th percentile); right, each row’s share of the foci with its range, and the rows mirrored about the dashed midline (gray steps). Of 1,241 foci at 1,564 pairs in 3,289 nuclei, 64.2% (range 61.9-66.6%) lie on the higher-γH2AX side, against 50.1% by chance and 49.6% (616 of 1,242) with the pairs ordered by GOLDFISH-X brightness. The uncut dishes lean the same way on few foci (40 of 58 in No light, 4 of 4 in No Cas9). **g**, Two nuclei of one field in the first batch’s 1 h dish of Dataset 3, whose two alleles each show two copies per color with RAD51 within 700 nm of both. An up-dw pair is an up and a dw spot of one nucleus that are each other’s nearest spot of the other color within 2 µm, and a double is two up-dw pairs of one nucleus whose up spots are partners and whose dw spots are partners. Each nucleus merges *ACTB*-up (magenta), *ACTB*-dw (green), RAD51 (cyan) and Hoechst (blue), with each allele boxed (Allele 1 solid, Allele 2 dashed), and each allele is enlarged as *ACTB*-up, *ACTB*-dw, their merge, and *ACTB*-up with RAD51. On the left, Allele 2 is a double with one RAD51 focus, counted at its longer member, and Allele 1 is one up-dw pair whose up and dw spots each hold two copies. On the right, each allele holds one up-dw pair beside a spot without a partner, so neither is a double. **h**, Median 3D distance between the two spots of an up-dw pair (up-dw distance), with its range. Columns hold 1,450, 1,668, 3,080, 3,021 and 2,626 pairs in 628, 687, 1,491, 1,550 and 1,405 nuclei (No Cas9 to 3 h). **i**, RAD51 asymmetry index, (foci nearer dw − foci nearer up) ÷ all foci within 700 nm of the pair, so 0 is no bias and +0.2 is 60% nearer dw, with its range (vertical line) and chance’s mean and middle 95% (gray dot and pale line; Methods). Uncut pools No Cas9 and No light (320 foci), and All cut dishes the six cut dishes (6,848 foci at 5,575 pairs); time points hold 2,531, 2,441 and 1,876 foci. The index was −0.07 uncut (range −0.18 to 0.05), +0.20 over all cut dishes (4,124 of 6,848 foci nearer dw; range 0.18-0.23), and +0.20, +0.22 and +0.18 at 30 min, 1 h and 3 h, with chance at 0.00 throughout. **j**, The foci of i’s All cut dishes in each pair’s frame, along the axis from the up spot (0 nm) toward the dw spot and across it, in 50 nm cells, as observed minus chance foci per 100 pairs. Color runs from white at 0 to red at 2.28 as (value ÷ top)², and cells below 0 are white. The window, −150 to 550 nm along by 0 to 400 nm across, holds 4,234 of the 6,848 foci (median up-dw distance 263 nm, middle half 185-370 nm). The profile gives each row’s share of the window’s foci (dots) and the same foci reflected about their pair’s midpoint (gray steps). Of the 4,528 foci within 300 nm of the line through the spots, including those beyond the window, 52.5% (2,379) lay between the spots, against 19.4% by chance. **k**, Each cell of j’s window against its mirror image, as the six cut dishes’ mean of the cell’s foci minus the same foci reflected about their pair’s midpoint, per 100 placed pairs (blue below 0, red above, on a symmetric scale ending at ±2.07). Outlines mark cells that differ from their reflections (two-sided one-sample *t*-tests over six dishes, df = 5, Benjamini-Hochberg correction at 5% across 112 cells). Fourteen cells had higher counts than their reflections and 18 had lower counts; other cells are not shown to differ. The map supports the tests of i and j. **l**, Median up-dw distance of pairs with a RAD51 focus within 700 nm minus that of pairs without, with its range (vertical line), beside its rate-matched null (gray dot, mean; pale line, middle 95%; Methods). No Cas9 and No light, one dish each and both negative controls, share one dark gray. All cut dishes pools the six cut dishes (8,727 pairs in 4,328 nuclei), and the time points hold the pairs of h. **m**, Brightness of the brightest RAD51 focus within 700 nm of each up-dw pair with RAD51, as a fold of the nuclear reference in d, against up-dw distance. The pairs of each time point (2,099, 1,987 and 1,488) are cut into six approximately equal-count distance bins (349 or 350, 331 or 332 and 248 pairs per bin), and each mark is a bin’s median fold at its median distance, with its range. **n**, In doubles with RAD51 at one member only, the median over doubles of the up-dw distance of the member with RAD51 minus the other’s, with its range and its rate-matched null under it (light dot, mean; pale line, middle 95%; Methods). The analysis included 62 doubles in the two uncut dishes and 233 in the six cut dishes (91 at 30 min, 81 at 1 h and 61 at 3 h). **o**, RAD51 foci at every double with RAD51 in the six cut dishes, members side by side with the longer at left. Across, the up spots sit at −1 and +1, and along, position runs from up (0) to dw (1) as a fraction of each member’s up-dw distance, in cells 1/3 unit across by 1/6 along. The window spans −2.5 to 2.5 across by −0.75 to 1.75 along. Color shows observed minus chance foci per 100 doubles, white at 0 and slightly below, to red at 2.94, and the color bar covers the rightmost strip. The 440 foci sit at 313 of 569 doubles in 550 nuclei. Of them, 61.6% (271) sat at the longer member (range 57.9-65.5%), against 52.7% by chance (middle 95%, 48.0-57.5%), and with the members ordered by up-spot brightness, 52.0% (229) sat at the brighter member, against 50.8% (46.1-55.7%). Scale bars, 10 µm in whole-nucleus views and 1 µm in enlarged crops. Display ranges were set separately for each image in **a**, **b** and **g**, including each allele row in **g**. Example images are shown before bead-based channel alignment. See [Supplementary Table X] for acquisition and projection settings. **Statistics.** Each dish is its own preparation and the unit of every test, which takes one value per dish from that dish’s own nuclei. Ranges are the middle 95% of 2,000 redraws of each dish’s nuclei, a spread over nuclei, not a confidence interval (CI), and pooled ranges redraw each dish’s nuclei separately. Loci, foci and pairs are counted in nuclei passing every imaged protein’s gate, including nuclei cut by the image border (Methods). Colors were aligned by offsets measured on beads. Time trends are lines against hours over the cut dishes, with the dataset or batch as a block. Against two-dish arms, Welch’s test was also run with each dish’s spread floored at its own range, and the larger *p* is reported. Tests behind one finding in the text are Holm-adjusted together (adj. *p*). Stars on i, l and n mark adj. *p* < 0.05 (*), < 0.01 (**) and < 0.001 (***). **c**, The gap (γH2AX or BRCA1 alone minus RAD51 alone) fell 9.1 percentage points per hour over the eight cut dishes (95% CI 4.3-13.8; *t* = −4.89, df = 5; *p* = 0.0045). **d**, Over the 12 cut dishes at 30 min to 3 h, association fell 4.8 percentage points per hour (95% CI 2.2-7.3; *t* = −4.39, df = 7; adj. *p* = 0.0032) and the median fold rose 1.64-fold per hour (95% CI 1.57-1.73; *t* = 23.86, df = 7; adj. *p* = 1.2 × 10⁻⁷). **e**, The ratio of split pairs (one locus γH2AX-positive) to their independent-marking count was 0.47 (95% CI 0.34-0.65; one-sample *t*-test on log ratios over the four cut dishes, *t* = −7.31, df = 3; *p* = 0.0053), and 0.62 for far pairs (95% CI 0.45-0.85; *t* = −4.81, df = 3; *p* = 0.017). **f**, Over the four cut dishes, the higher-γH2AX side’s share exceeded the brightness-ordered map’s by 14.1 percentage points (95% CI 6.8-21.4; one-sample *t* = 6.14, df = 3; adj. *p* = 0.0087) and chance 1.28-fold (95% CI 1.19-1.38; *t* = 10.75, df = 3; adj. *p* = 0.0034). **h**, The mean of the dish-level median up-dw distances was 78.37 nm higher in the six cut dishes than in the two uncut dishes (95% CI 61.65-95.08; Welch’s *t* = 11.47, df = 6.00; adj. *p* = 5.3 × 10⁻⁵). **i**, The stars beside All cut dishes test the index against chance (+0.20, 95% CI 0.18-0.23; one-sample *t* = 18.49, df = 5), and those on the bracket test the six cut dishes against the two uncut (+0.27, 95% CI 0.15-0.39; Welch’s *t* = 4.39, df = 3,993.62, the uncut spread floored and counted as known), adj. *p* = 2.6 × 10⁻⁵ each, adjusted with the test of j. **j**, The share between the spots was 2.74 times chance over the six cut dishes (95% CI 2.34-3.22; one-sample *t*-test on log ratios, *t* = 16.29, df = 5; adj. *p* = 2.6 × 10⁻⁵). **l**, The star beside All cut dishes tests each dish’s difference less its null, averaged over the six dishes, +36.20 nm (95% CI 5.90-66.50; one-sample *t* = 3.07, df = 5; adj. *p* = 0.037), and the bracket tests 3 h against uncut (+70.42 nm, 95% CI 28.52-112.32; Welch’s *t* = 7.23, df = 2.00; adj. *p* = 0.037). The difference less its null rose 23.45 nm per hour (95% CI 13.33-33.58; *t* = 7.37, df = 3; adj. *p* = 0.015), the three tests adjusted together. **m**, The median brightest fold of pairs with RAD51 rose 1.64-fold per hour over the six cut dishes (95% CI 1.49-1.79; fitted in log, *t* = 17.01, df = 3; *p* = 4.4 × 10⁻⁴). **n**, The stars beside All cut dishes test each dish’s median difference less its own null, averaged over the six dishes, +70.96 nm (95% CI 42.59-99.34; one-sample *t* = 6.43, df = 5; adj. *p* = 0.0027). **o**, Per dish, the share at the longer member exceeded that at the brighter member by 10.0 percentage points (95% CI 4.4-15.5; one-sample *t* = 4.64, df = 5; *p* = 0.0056).

#### Repair protein association and RAD51 intensity change over time

After synchronized DSB induction, loci with γH2AX (Dataset 1) or BRCA1 (Dataset 2) alone outnumbered loci with RAD51 alone at 15 min (20.7% vs 14.0% and 26.4% vs 2.3% of labeled loci, respectively; Fig. 3c). At 3 h, loci with RAD51 alone were the more frequent in both datasets (25.0% vs 7.1% and 11.2% vs 6.6%, respectively). Across cut dishes, the fraction with γH2AX or BRCA1 alone minus the fraction with RAD51 alone fell by 9.1 percentage points per hour (*p* = 0.0045). The fractions of loci positive for γH2AX or BRCA1, including those also positive for RAD51, were highest at 30 min and lowest at 3 h (Fig. S3B).

Between 30 min and 3 h after photoactivation, median RAD51 focus intensity rose while the fraction of labeled loci in cut dishes carrying a focus fell. Across all sampled time points, that fraction was 49.8%, 59.3%, 56.4% and 47.2% at 15 min, 30 min, 1 h and 3 h, respectively. From 30 min to 3 h, median RAD51 focus intensity rose from 1.05 to 3.63 times its nuclear reference, the median intensity of that protein’s spots away from all labeled loci in the same nucleus (Fig. 3d). Over that interval, the fitted decline in the fraction was 4.8 percentage points per hour (adj. *p* = 0.0032), and normalized intensity increased 1.64-fold per hour (adj. *p* = 1.2 × 10⁻⁷, Fig. S3C). Over the same interval, median BRCA1 focus intensity ranged from 1.18 to 1.21 times its nuclear reference (Fig. S3C).

#### Paired loci share γH2AX marking and show asymmetric RAD51 localization

Neighboring *ACTB* loci in the same nucleus tended to share γH2AX marking. In Dataset 1’s cut dishes, 22.0% of pairs had only one γH2AX-positive locus, compared with 45.1% expected under independent marking (*p* = 0.0053, Fig. 3e). This deficit persisted in pairs 880 nm or more apart (*p* = 0.017), consistent with a shared damage response after synchronized DSB induction by light-activated Cas9 ribonucleoprotein.

Within *ACTB* locus pairs, RAD51 foci favored the side with stronger γH2AX marking. In cut dishes, 64.2% of foci lay on that side, compared with 49.6% on the side with stronger GOLDFISH-X signal in the control map (adj. *p* = 0.0087, Fig. 3f and Fig. S3D). When only one locus was γH2AX-positive, 75.5% of RAD51 foci lay on the damage-marked side, compared with 50.1% expected by chance (adj. *p* = 1.8 × 10⁻⁴, Fig. S3D).

#### Two-color GOLDFISH-X measures DNA separation and maps RAD51

In Dataset 3, we labeled DNA upstream (up) and downstream (dw) of the break with two-color GOLDFISH-X and imaged RAD51 by immunofluorescence (Fig. 3g). We measured the 3D distance between these labels (up-dw distance) and mapped the positions of RAD51 foci relative to them. Median up-dw distance was greater in cut dishes (240.35, 260.25 and 265.69 nm at 30 min, 1 h and 3 h after photoactivation, respectively) than in uncut controls (174.78-180.34 nm, adj. *p* = 5.3 × 10⁻⁵, Fig. 3h). We used the 99th percentile of pooled uncut up-dw distances as a common cutoff across dishes, so about one uncut pair in a hundred exceeds it by construction. The fractions of pairs exceeding it were 1.7% and 5.0% at 30 min and 1 h, respectively. This fraction was highest at 3 h (15.5% vs 0.6-1.5% in the two uncut dishes, adj. *p* = 0.014 for 3 h vs uncut, Fig. S3J).

After cleavage at *ACTB*, RAD51 foci were biased toward the downstream label and enriched between the two DNA labels. Of the foci within 700 nm of either label, 60.2% lay closer to the downstream label, an asymmetry index of +0.20, compared with 0.00 expected by chance and −0.07 in uncut controls (adj. *p* = 2.6 × 10⁻⁵ for both comparisons, Fig. 3i-k). Among foci within 300 nm of the line joining the labels, 52.5% lay between them, compared with 19.4% expected by chance (adj. *p* = 2.6 × 10⁻⁵, Fig. 3j).

#### RAD51 association and intensity vary with up-dw distance

Across the six cut dishes, median up-dw distance was 30.11 nm greater for pairs with RAD51 than for pairs without it. Had RAD51 associated with each dish’s pairs at one rate regardless of up-dw distance, matched to the observed rate, the expected difference would have been 0.59 nm (adj. *p* = 0.037 for the comparison across dishes, Fig. 3l). The observed difference was largest at 3 h (81.49 nm vs 15.86 and 26.41 nm at 30 min and 1 h, respectively). The excess over this expectation increased by 23.45 nm per hour (adj. *p* = 0.015) and was larger in the 3 h dishes than in the uncut dishes (adj. *p* = 0.037).

RAD51 foci were brighter at later time points, and more widely separated up-dw pairs carried brighter foci in the 1 h and 3 h dishes. For up-dw pairs with RAD51, the median intensity of the brightest associated focus, normalized to its nuclear reference, increased 1.64-fold per hour from 30 min to 3 h (*p* = 4.4 × 10⁻⁴, Fig. 3m). When we split pairs at each dish’s median up-dw distance, the longer-to-shorter ratio of median focus intensity was 1.23 times its chance expectation across the 1 h and 3 h dishes (*p* = 0.038, Fig. S3L).

#### RAD51 foci favor longer up-dw pairs within the same nucleus

Up-dw distances were greater in RAD51-associated pairs even when we compared pairs within the same nucleus. The median difference between pairs with and without RAD51 was 29.89 nm, compared with 2.76 nm expected by chance (adj. *p* = 0.021, Fig. S3M). In doubles (two neighboring up-dw pairs) with RAD51 at only one member, that member’s up-dw distance exceeded its neighbor’s by a median of 69.90 nm, compared with 1.47 nm expected by chance (adj. *p* = 0.0027, Fig. 3n). We then mapped foci in all doubles with RAD51, ordering the two members by up-dw distance and, as a control, by upstream-label brightness. The longer member accounted for 61.6% of foci (52.7% expected by chance), compared with 52.0% for the brighter member (*p* = 0.0056, Fig. 3o and Fig. S3N).

Combining GOLDFISH-X with immunofluorescence let us measure repair protein association at defined times after synchronized DSB induction and relate RAD51 position and intensity to the 3D separation of the DNA flanking the break.

### GOLDFISH-X measures nascent transcription at single loci in brain tissue

In brain tissue, nuclear RNA foci have been used to identify sites of *Arc* and *Fos* transcription^35,36^. We asked whether labeling *Fos* DNA in brain sections would let us quantify nascent RNA at individual loci and relate it to cellular signaling. In two mouse brain sections, we combined GOLDFISH-X labeling of *Fos* loci with RNA FISH for *Fos* mRNA and immunostaining for phosphorylated ribosomal protein S6 (pS6), a marker of neuronal activation^37^, in the same cells (Fig. 4a,b). We classified cells by their *Fos* mRNA counts (Fos⁺ or Fos⁻) and pS6 signal (pS6⁺ or pS6⁻). The two calls went together in the same cells. The Fos⁺ fraction was 2.43 times as high in pS6⁺ cells as in pS6⁻ cells (64.4% vs 26.5%, adj. *p*< 2 × 10⁻⁴). The pS6⁺ fraction was 3.26 times as high in Fos⁺ cells as in Fos⁻ cells (43.8% vs 13.5%, adj. *p* < 2 × 10⁻⁴; Fig. 4c).

**Fig. 4.**
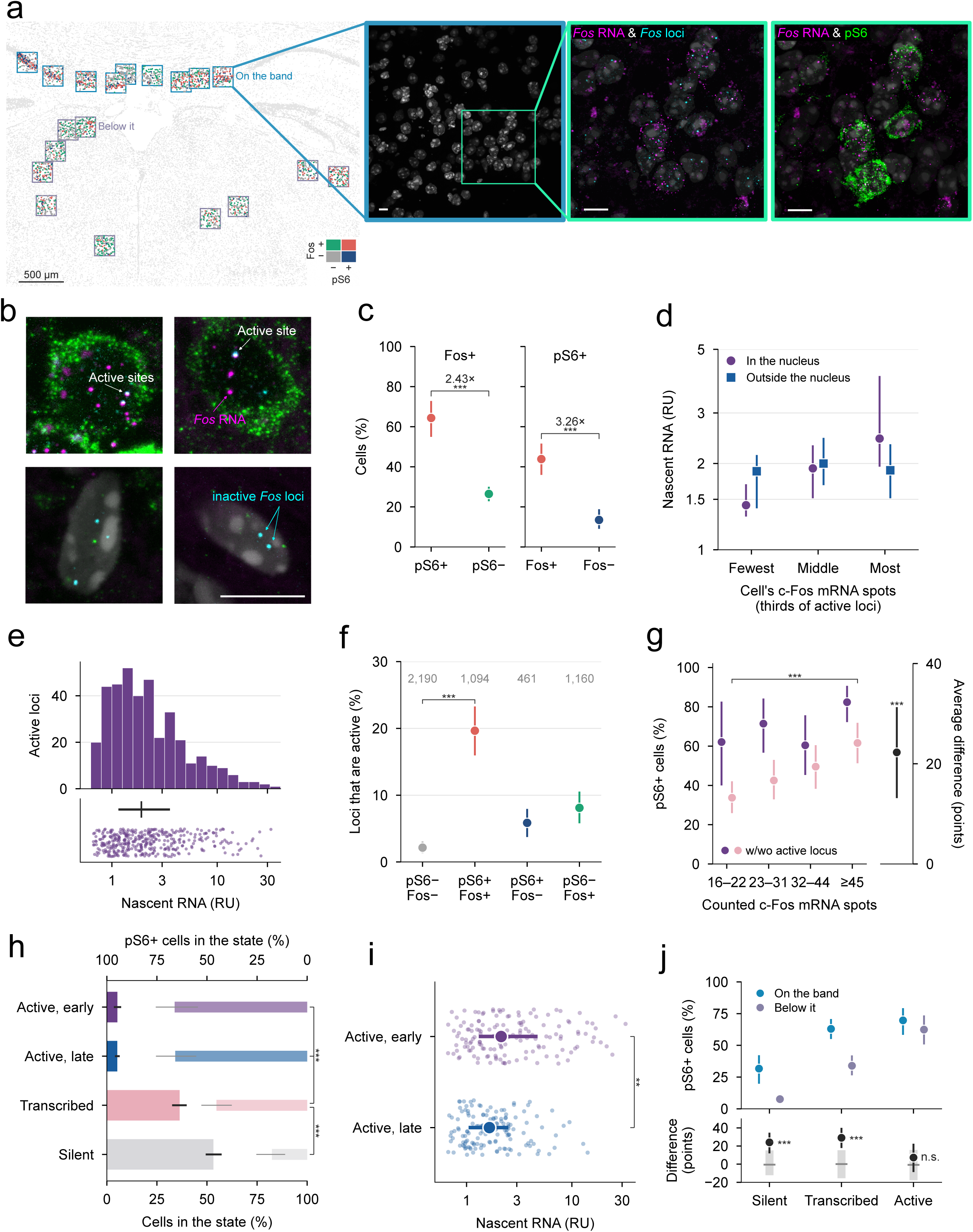
GOLDFISH-X measures nascent transcription at single loci in brain tissue. Two PFA-fixed brain sections from one mouse (sections 1 and 2) were imaged for *Fos* loci by GOLDFISH-X, *Fos* mRNA by RNA FISH and phosphorylated ribosomal protein S6 (pS6) by immunostaining, in the same cells. Cells were called Fos⁺ or Fos⁻ by their *Fos* mRNA spot count and pS6⁺ or pS6⁻ by their pS6 signal (Methods), giving four call groups. GOLDFISH-X marks the *Fos* loci it detects, on average fewer than two per whole nucleus (Methods), so in cells with one detected locus, “no detected active locus” (g, h, j) refers to that locus. **a**, Section 1. Dots, cells colored by call group (key); squares, its 19 fields; gray, nuclei from a 10× Hoechst scan. The band was set on both sections’ maps (Methods). Right, the rightmost field on the band (blue), showing nuclei (Hoechst, gray). The boxed region is enlarged in the next two images, left with *Fos* loci (cyan) and *Fos* RNA (magenta) and right with *Fos* RNA and pS6 (green), each over nuclei. **b**, Two active early cells (top) and two silent cells (bottom) of section 1, showing *Fos* loci (cyan), *Fos* RNA (magenta) and pS6 (green), with nuclei (Hoechst, gray) in the silent cells. The cells were among the five of their state nearest its typical values (Methods). **c**, Fos⁺ fraction of pS6⁺ and pS6⁻ cells and pS6⁺ fraction of Fos⁺ and Fos⁻ cells, over 4,919 cells; colors give the call group counted (key in a). Ratios (brackets), 2.43 times (95% interval 2.08-2.84) and 3.26 times (2.43-4.50), adj. *p* < 2 × 10⁻⁴ each. **d**, Median nascent RNA in thirds of the 383 active loci, ranked by their cell’s *Fos* mRNA spots in the nucleus (circles) or outside it (squares). RU, the brightness of one *Fos* mRNA in the same section (Methods). Spearman ρ with the spot count was 0.33 (0.20-0.42; adj. *p* < 2 × 10⁻⁴) in the nucleus and 0.05 (−0.05 to 0.14; not tested) outside it, a difference of 0.28 (0.17-0.37; adj. *p* < 2 × 10⁻⁴). **e**, Nascent RNA of the 383 active loci, as a histogram and as dots, one per locus; bar, median and interquartile range. **f**, Active fraction of detected loci by call group (numbers, loci). pS6⁺/Fos⁺ over pS6⁻/Fos⁻ (bracket), 9.16 times (6.43-14.17), *p* < 1 × 10⁻⁴. Loci were detected more often in pS6⁺/Fos⁺ than in pS6⁻/Fos⁻ cells (1.37 against 0.72 per whole nucleus), and active loci were brighter than inactive ones (Fig. S4C). The ratio could be underestimated if missed inactive loci were concentrated in pS6⁻/Fos⁻ cells. **g**, pS6⁺ fraction of Fos⁺ cells with (violet) or without (light red) a detected active locus, in four bins of *Fos* mRNA spots (290, 249, 266 and 249 cells). Right, their difference averaged over bins weighted by cells, +22.3 percentage points (13.2-31.3). Bracket, the rise in cells without one, first bin to last, +27.9 points (16.9-38.6). Adj. *p* < 2 × 10⁻⁴ each. Panels g-j draw on the 2,360 cells that lie wholly within their field and have at least one detected *Fos* locus (1,240 in section 1 and 1,120 in section 2), h and j on all of them, g on the Fos⁺ cells among them and i on the active loci of active cells. **h**, Thick bars extend from the left and show the fraction of cells in each state (bottom axis). Thin bars extend from the right and show the pS6⁺ fraction within each state (top axis). From top to bottom, the states contain 124, 123, 857 and 1,256 cells. Cells with a detected active locus are active early at or above the median nuclear *Fos* mRNA fraction (0.35) and active late below it (Methods). The labels give an order of activity. Cells without a detected active locus are transcribed (Fos⁺) or silent (Fos⁻). Brackets, pS6⁺ fraction of both active states against transcribed cells, +20.7 points (13.3-27.9), and of transcribed against silent cells, +27.7 points (20.3-34.4), adj. *p* < 2 × 10⁻⁴ each. **i**, Nascent RNA of active loci in active early (148 loci) and late (141 loci) cells; dots, single loci; large dot and bar, median and interquartile range. Median ratio, early over late (bracket), 1.29 times (1.12-1.63), *p* = 0.0010. **j**, Top, pS6⁺ fraction of silent, transcribed and active cells on the band (978 cells, 14 fields) and below it (1,382 cells, 25 fields). Bottom, band minus below; gray bars and ticks, middle 95% and mean of the shuffled differences. Silent +24.1 points (11.9-34.7) and transcribed +29.1 (17.8-40.0), adj. *p* =3.2 × 10⁻⁴ each; active +7.3 (−8.7 to +22.6), adj. *p* = 0.35. These were adjusted together with the field-mean pS6⁺ difference over all cells, +18.2 points (9.8-26.0), adj. *p* = 3.6 × 10⁻⁴. The band is the same border in both sections, not the same anatomy, and its fields hold more cells with larger nuclei (Fig. S4E). Scale bars, 500 µm on the section map and 10 µm in the fluorescence micrographs. Display ranges were set separately for each image in **a** and **b**. See [Supplementary Table X] for acquisition and projection settings. **Statistics.** Marks in c-j pool the two sections, which sampled different brain regions and so are not replicates; each section’s values are in Figs. S4A to S4E. The field is the unit of every interval and test (39 fields, 19 in section 1 and 20 in section 2). Error bars, 95% intervals from redrawing fields within each section (Methods), except in e and i. Tests are two-sided, bootstrap tests over these redraws (c, d, f-i) or permutation tests shuffling region labels among each section’s fields (j; Methods). Tests in each of c, d, g, h and j are Holm-adjusted together (adj. *p*); f and i carry one test each (*p*). Stars, adjusted *p* < 0.05 (*), < 0.01 (**) and < 0.001 (***); n.s., ≥ 0.05.

Nascent RNA at active *Fos* loci correlated more strongly with *Fos* mRNA counts in the nucleus than outside the nucleus (Fig. 4d). We defined a *Fos* locus as active when its GOLDFISH-X spot colocalized in 3D with a *Fos* RNA spot. We quantified nascent RNA from the fluorescence of the colocalized RNA spot and defined one RNA unit (RU) as the reference fluorescence of a single *Fos* mRNA in the same tissue section. The median nascent RNA signal was 1.91 RU per active locus (Fig. 4e). Spearman ρ was 0.33 for counts in the nucleus and 0.05 for counts outside the nucleus (adj. *p* < 2 × 10⁻⁴ for both the correlation in the nucleus and the difference between the two).

Among detected loci, the active fraction was 9.16 times as high in pS6⁺/Fos⁺ cells as in pS6⁻/Fos⁻ cells (19.7% vs 2.1%, *p* < 1 × 10⁻⁴, Fig. 4f). We then grouped Fos⁺ cells with at least one detected locus by *Fos* mRNA count to compare pS6⁺ fractions. In cells with no detected active locus, the pS6⁺ fraction rose with the count, from 33.7% at 16-22 spots to 61.6% at ≥45 spots. At matched counts, it was 22.3 percentage points higher in cells with a detected active locus, averaged over the four count bins weighted by their cells (adj. *p* < 2 × 10⁻⁴ for both comparisons, Fig. 4g).

Among cells with at least one detected *Fos* locus, we classified those with a detected active locus as active and the rest as transcribed (Fos⁺) or silent (Fos⁻; Fig. 4b). Because newly made *Fos* mRNA is initially nuclear^36^, we used a higher nuclear fraction (the fraction of a cell’s *Fos* mRNA in its nucleus) as a proxy for an earlier phase of activity. We classified active cells at or above the median nuclear fraction as active early and those below it as active late (Fig. 4h). The pS6⁺ fraction was highest in the two active states combined (66.0%), intermediate in transcribed cells (45.3%) and lowest in silent cells (17.6%; adj. *p* < 2 × 10⁻⁴ for active vs transcribed and for transcribed vs silent, Fig. 4h). Median nascent RNA per active locus was higher in early than late active cells (2.13 vs 1.65 RU, 1.29 times, *p* = 0.0010, Fig. 4i).

We assigned each field to a band marked on the section maps or to the region below it (Fig. 4a). Across both sections, fields on the band had a higher mean pS6⁺ fraction than fields below it (35.4% vs 17.2%, adj. *p* = 3.6 × 10⁻⁴), while their Fos⁺ fractions were similar (34.5% vs 36.2%, Fig. S4E). Among cells with at least one detected locus, the pS6⁺ fraction was higher on the band by 24.1 percentage points in silent cells and 29.1 points in transcribed cells (adj. *p* = 3.2 × 10⁻⁴ for both). The estimated difference in active cells was +7.3 points, with an interval spanning zero (adj. *p* = 0.35, Fig. 4j).

In brain tissue, GOLDFISH-X let us quantify nascent RNA at individual loci and relate it to each cell’s mRNA abundance and distribution, pS6 status and position in the section.

## Discussion

GOLDFISH-X labels nonrepetitive DNA without heat denaturation. Across experiments in PFA-fixed cells and tissue sections, we imaged genomic loci in the same round as single mRNA molecules, nascent transcripts, XIST clouds and proteins including AIRE, DNA repair factors and pS6. We also detected sub-kilobase DNA targets and measured differences of tens of nanometers in 3D promoter-enhancer distance across primary T-cell populations.

Compared with Rep-X unwinding, GOLDFISH-X yielded brighter *MUC4* spots and detected at least two spots in a larger fraction of nuclei. These gains could reflect more complete exposure of the target strand, reduced re-annealing, or both.

In one imaging round, a larger fraction of detected *RIC8A* loci had nearby RNA with GOLDFISH-X than with either CDF1 or CDF2 (Fig. 1s). CDF1, fixed as for GOLDFISH-X, also detected *RIC8A* in fewer nuclei. With CDF2, the measured RNA-to-locus distances were greater than with GOLDFISH-X (Fig. S1M). This lower agreement between RNA and DNA signals may reflect nonspecific spots in either channel, missed loci, or greater separation between genuine RNA and DNA signals.

Marking *RIC8A* directly let us measure AIRE proximity at loci without detectable nascent RNA. Among these loci with a nearby punctum, wild-type AIRE puncta lay closer than expected by chance, and this difference from chance was smaller for ΔPHD1. The comparison is consistent with Huoh et al.’s model in which PHD1 keeps AIRE dispersed until it assembles at CBP/p300-rich enhancers^29^. It also raises the question of whether wild-type AIRE remains near *RIC8A* between transcription bursts.

In brain sections, marking *Fos* loci let us relate locus activity to signaling at matched cellular mRNA counts. At those counts, pS6 positivity was more frequent in cells with a detected active locus. Incomplete recovery of *Fos* loci may reflect difficulties in delineating nuclear boundaries or limited enzyme penetration into the tissue.

Labeling DNA on both sides of the *ACTB* break let us map RAD51 relative to the flanking regions. The labels were farther apart in pairs with RAD51, raising the question of how this separation relates to the cohesin-driven chromatin scanning that accompanies RAD51-mediated homology search^3^. Our fixed-cell measurements leave open whether greater separation precedes or follows RAD51 association. What determines the bias of RAD51 foci toward the downstream label, and whether it recurs at other breaks, remain open questions.

Sequential rounds of labeling and signal removal, as in DNA-MERFISH^11^ and DNA seqFISH+^12^, provide a route to imaging more loci in the same cells with GOLDFISH-X. The probe sets for the *Pdcd1* promoter and enhancer, both sides of the *ACTB* break, the *Fos* locus and selected *MUC4* segments already separate genomic-targeting probes from fluorescent readout probes, providing a starting point for exchanging readouts between rounds. Repeated readout of the same target could also help recover dim signals at a lower detection threshold if non-specific spots rarely recur at the same position after stripping.

GOLDFISH-X expands the spatial multi-omics toolkit by combining targeted DNA labeling, without heat denaturation, with RNA FISH and immunostaining in one imaging round. By relating molecular activity to the positions of specific loci within individual cells, GOLDFISH-X can help reveal how genome organization shapes gene regulation, DNA repair and other nuclear processes.

## Methods

### Cell lines and culture

Human retinal pigment epithelial (RPE1) cells were grown in DMEM/F-12 (Gibco, 11320033) and U2OS cells (ATCC, HTB-96) in DMEM (Corning, 10-013-CV), each supplemented with 10% fetal bovine serum (Corning, 35-011-CV) and 1× antibiotic-antimycotic (Gibco, 15240062). 4D6 cells, a human thymic epithelial line carrying doxycycline-inducible wild-type or ΔPHD1 AIRE-FLAG^29^, were grown in RPMI with 10% fetal bovine serum and 1% L-glutamine. AIRE-FLAG was induced with doxycycline for 24 h, at 1 µg/mL for wild-type and 0.05 µg/mL for ΔPHD1, the dose at which Huoh et al. matched ΔPHD1 AIRE-FLAG expression to wild-type at 1 µg/mL. All cells were maintained at 37 °C in 5% CO2 and passaged with 0.05% trypsin/EDTA (Thermo Fisher, 25300120). Cells were plated on 35 mm glass bottom dishes (Cellvis, D35-14-1.5-N) coated with 1 µg/cm² collagen (Thermo Fisher, A1048301). RPE1 is near-diploid^39^, so a nucleus carries two copies of *MUC4* at 3q29, while U2OS is aneuploid.

### Brain tissue

Adult C57BL/6 mice from JAX were housed in individually vented cages under a standard 12/12 h light/dark cycle with ad libitum access to food and water. Animals were euthanized via isoflurane overdose followed by cervical dislocation. Dissected brains were embedded in OCT and flash frozen on dry ice. 10 µm-thick sections were transferred to poly-D-lysine-coated 35 mm glass bottom dishes (Cellvis, D35-14-1.5-N) and stored at −80 °C until fixation.

### Guide RNAs and probes

Oligonucleotides were ordered from Integrated DNA Technologies. Cas9 binding sites were chosen as described^20^, with every guide RNA binding the same strand and probes designed against that strand, tiling the sequence between adjacent sites. Adjacent sites were spaced 250 to 350 bp apart. Guide RNAs were transcribed *in vitro* (New England Biolabs, E3322S). We removed probes with strong off-target matches elsewhere in the genome, and placed each DNA probe set in a region separate from the RNA FISH probes of the same experiment, so that neither set can bind the other’s target. RNase was therefore omitted from every experiment that imaged RNA, and was applied to one ablation dish in Fig. 1f-h. Directly dye-conjugated DNA probes were HPLC-purified. Each probe set, with its oligo count and the DNA it covers, is in Supplementary Table X.

### Proteins

The Cas9-H840A nickase (nCas9) and Rep-X, an engineered *Escherichia coli* Rep helicase, were purified as described^20,40^.

### DNA break induction at ACTB

Synchronized double-strand breaks were induced at *ACTB* exon 2 with light-activated Cas9 ribonucleoprotein^34^, as described^25^. Cas9 was assembled with a caged guide RNA, nucleofected into RPE1 cells, and activated by a 30 s pulse of 365 nm light, which defines time zero. Cells were fixed 15 min to 3 h after activation, alongside uncut controls without Cas9 or without light.

### Fixation

Unless stated otherwise, cells and tissue sections were fixed in 1% paraformaldehyde (PFA) with 0.5% Triton X-100 for 5 min on ice, quenched in 0.02% sodium borohydride for 2 min on ice, treated with 0.1 M HCl for 2 min on ice and neutralized in 2× SSC for 5 min on ice, with rinses in PBS containing 0.1% Triton X-100 between steps. The cells of Fig. 1b,c were fixed instead in methanol-acetic acid (MAA, 1 to 1 by volume) for 20 min at −20 °C.

### Immunofluorescence

Immunostaining preceded GOLDFISH-X labeling. Primary antibodies were applied in 3% BSA with 0.2% Triton X-100 in PBS overnight at 4 °C. Dishes were rinsed twice in PBS with 0.1% Triton X-100 and then washed three times for 10 min in the same buffer with 3% BSA added. Secondary antibodies were applied in 3% BSA with 0.5% Triton X-100 in PBS for 45 min at room temperature, and dishes were washed as before without BSA. The primary antibodies were γH2AX at 1:500 (Abcam, ab26350), BRCA1 at 1:200 (Santa Cruz, sc-6954), RAD51 at 1:500 (Sigma-Aldrich, PC130), pS6 (Ser235/236) at 1:500 (Cell Signaling Technology, 2211) and anti-FLAG clone M2 at 1:300 (Sigma-Aldrich, F1804). The secondary antibodies were goat anti-rabbit Alexa Fluor 488 (Invitrogen, A11008) and goat anti-mouse Alexa Fluor 568 (Invitrogen, A11004), both at 1:500, and donkey anti-mouse Alexa Fluor 488 at 1:300 (Jackson ImmunoResearch, 715-545-151) for AIRE-FLAG.

### GOLDFISH-X labeling

Dishes were incubated with nickase ribonucleoprotein at 20 nM per guide RNA for 2 h at 37 °C in binding buffer (20 mM HEPES pH 7.5, 100 mM KCl, 5 mM MgCl2, 5% glycerol, 0.1% Tween-20, 1% BSA, 1 mM DTT and 0.1 mg/mL yeast tRNA), then with Klenow fragment (New England Biolabs, M0210L) and Exo III (New England Biolabs, M0206L) in 1× rCutSmart buffer for 1.5 h at 37 °C. Probes were hybridized at 0.2 nM per oligonucleotide in 20% formamide, 2× SSC, 0.2% BSA, 0.1 mg/mL yeast tRNA and 10% dextran sulfate for 1.5 h at 37 °C, and dishes were then washed three times in 20% formamide and 2× SSC for 15 min at 37 °C. Where RNA was imaged, RNA FISH probes were added with the GOLDFISH-X probes in the same hybridization, and RNasin Plus Ribonuclease Inhibitor (Promega, N2611) was included at every step. Nuclei were stained with Hoechst. For the ablation dish of Fig. 1f-h, an RNase cocktail (Invitrogen, AM2286) was applied after the exonuclease step for 30 min at 37 °C.

### Comparators

In the conventional DNA FISH comparison (CDF), genomic DNA was denatured at 95 °C for 5 min and probes were then hybridized in the same buffer, at the same concentration and for the same 1.5 h as in GOLDFISH-X. CDF1 cells were fixed as above, and CDF2 cells in 4% PFA for 10 min at room temperature, as described^11^. In both sets the RNA probes were added with the DNA probes after denaturation. In the Rep-X arms of Fig. 1b-e, nCas9 was applied as above and Rep-X replaced the two exonucleases.

### Microscopy

Widefield images were acquired on a Nikon Eclipse Ti microscope with the Perfect Focus System, a Sola II LED light source, an Apo TIRF 60× oil objective (NA 1.49) and an Andor DU-888 EMCCD camera at an electron-multiplying gain of 300. Confocal images were acquired on a Nikon Ti2 microscope with a Yokogawa CSU-W1 spinning-disk unit and 50 µm pinholes, an LUN-F laser unit, an Andor Zyla sCMOS camera, and a Plan Apo λD 60× oil objective (NA 1.42), a Plan Apo λ 100× oil objective (NA 1.45), or a Plan Apo λD 10× objective (NA 0.45) for the tiled section scan of Fig. 4a. Both microscopes were run with NIS-Elements and 1×1 binning. Acquisition and display settings for each figure are in Supplementary Table X.

### Image analysis

Nuclei were segmented from the Hoechst channel, and spots were detected and fitted in three dimensions in each fluorescence channel. Spots were counted above a per-channel intensity threshold, and a locus was assigned an RNA spot, a repair protein focus or an AIRE punctum when one lay within a set 3D distance of it. Chance levels were built by placing each locus at random positions within its own nucleus and applying the same rule. The full procedure for each experiment, with every threshold, gate and chance model and the value applied, is in the Supplementary Methods and Supplementary Tables.

